# A massively parallel screening platform for engineering stabilizing 3′UTRs in chemically modified mRNA

**DOI:** 10.64898/2026.12.15.774430

**Authors:** Siran Zhu, Yumiao Gao, Hengxin Liu, Zan Chen, Xiaoyu Shi, Xupu Deng, Jiabin Wen, Shanshan Feng, Chanyuan Guo, Jiayu Chen, Guanggang Ma, Ji Zhang, Wu Wei, Zhikang Qian

## Abstract

The stability of chemically modified mRNA is a major determinant of protein expression and an important factor in the development of mRNA-based therapeutics. However, systematic identification of functional regulatory elements in modified mRNA remains challenging, and current optimization strategies largely rely on naturally occurring sequences or rational design. Here, we establish a massively parallel screening platform for the functional discovery of artificial 3′ untranslated regions (3′UTRs) in chemically modified mRNA. The platform combines a randomized 3′UTR library containing approximately 8 × 10⁶ unique sequences with time-resolved cellular screening, unique molecular identifier (UMI)-based next-generation sequencing, and quantitative mRNA half-life profiling. Using this approach, we identified multiple artificial 3′UTRs that enhanced mRNA stability and sustained protein expression. The lead candidate, N8, improved cumulative reporter expression across multiple cell lines and coding sequences, and enhanced protein production from lipid nanoparticle (LNP)-formulated mRNA in vivo. Mechanistic characterization identified a CNGGN stem-loop motif associated with ZCCHC14/TENT4-dependent mixed tailing. Disruption of this motif, pharmacological inhibition of TENT4, or knockout of ZCCHC14 impaired the stabilizing activity of the identified sequences. Notably, N8 increased human erythropoietin (hEPO) production by up to approximately 60-fold compared with an established mRNA benchmark in vitro and in vivo. Together, this study establishes a scalable platform for functional screening and characterization of regulatory sequences in chemically modified mRNA. This approach provides a useful tool for mRNA sequence engineering and may facilitate the development of mRNA-based vaccines and immunotherapeutic strategies.

## Introduction

The development of mRNA technology has expanded rapidly since the COVID-19 pandemic. Beyond vaccines, mRNA-based platforms are now being explored for a wide range of therapeutic applications, including in vivo CAR-T cell engineering, neoantigen vaccines, and genome editing. These applications take advantage of the flexibility, scalability, and transient nature of mRNA delivery.^1–9^ However, rapid degradation of mRNA after its release into the cytoplasm remains a major challenge. Limited mRNA stability can restrict the magnitude and duration of protein expression, potentially reducing therapeutic performance. Therefore, improving mRNA stability is an important step toward developing more effective mRNA-based therapeutics.

The 3′ untranslated region (3′UTR) plays an important role in post-transcriptional regulation of mRNA stability. It contains sequence motifs and secondary structures that interact with RNA-binding proteins (RBPs) and microRNAs (miRNAs), which can either promote mRNA degradation or protect transcripts from decay.^10–12^ Several studies have used massively parallel reporter assays (MPRAs) to identify regulatory elements associated with mRNA stability.^13,14^ However, existing approaches have largely focused on naturally occurring sequences from eukaryotic or viral transcripts, often combined with database mining or rational sequence design. These strategies may not fully capture the regulatory features that determine the stability of chemically modified mRNA. In particular, chemical modifications such as N1-methylpseudouridine (m1ψ) may alter RNA structure and protein recognition, making it important to evaluate regulatory elements directly in the context of modified transcripts. Artificial 3′UTRs provide an alternative sequence space that can be explored without being restricted to naturally occurring regulatory elements. A scalable screening strategy is therefore needed to identify and characterize functional artificial 3′UTRs directly in chemically modified mRNA.

In this study, we developed a massively parallel screening platform to identify functional artificial 3′UTRs directly from a chemically modified mRNA library. The platform combines a randomized sequence library, time-resolved cellular screening, unique molecular identifier (UMI)-based next-generation sequencing, and quantitative analysis of mRNA decay. Using this approach, we identified multiple artificial 3′UTRs with enhanced stabilizing activity and selected N8 as a lead candidate for further characterization. We then evaluated its performance across different reporter systems and cell lines, investigated the sequence and structural features associated with its stabilizing activity, and examined the involvement of the ZCCHC14/TENT4 pathway. Finally, we assessed the ability of selected 3′UTRs to improve protein expression from lipid nanoparticle-formulated mRNA in vivo. Together, this work provides a scalable approach for functional screening and engineering of regulatory sequences in chemically modified mRNA.

## Materials and Methods

### 1. Construction of a randomized 3’UTR library

To generate a diverse library of artificial 3′UTRs, we synthesized DNA oligonucleotides containing a 130-nt fully degenerate region (N130) flanked by constant homology arms. The oligonucleotides were purified by HPLC followed by PAGE (Genewiz) and assembled into a pUC57 plasmid between the destabilized EGFP (d2EGFP) coding sequence and a constant downstream region. The plasmid library was transformed into *E. coli*, and more than 10⁷ clones were pooled. Library diversity was assessed by next-generation sequencing (NGS).

The plasmid library was linearized using BsaI and used as a template for in vitro transcription (IVT) with a T7 High Yield RNA Transcription Kit (Novoprotein). All uridine residues were replaced with N1-methylpseudouridine (m1ψ) during transcription. A poly(A) tail of approximately 150 nt was subsequently added using *E. coli* poly(A) polymerase (Novoprotein).

### 2. UMI-based profiling and quantitative analysis of mRNA stability

The randomized mRNA library was evaluated using a time-resolved cellular screening approach. HEK293T cells (EK-Bioscience) were seeded at 5 × 10⁶ cells per 10-cm dish and transfected with 10 μg of the mRNA library using Lipofectamine MessengerMAX (Invitrogen). Cells were harvested at 3, 24, 48, and 72 hours after transfection. Three biological replicates were prepared for each time point. Total RNA was isolated using TRIzol reagent (Invitrogen).

Library-derived mRNA was reverse-transcribed using a specific primer targeting the constant region. A 16-nt unique molecular identifier (UMI) was incorporated into the primer to enable the identification and removal of PCR duplicates. Equal amounts of cDNA were used for NGS library preparation and sequencing on an Illumina NovaSeq platform. The input mRNA library was processed using the same procedure to establish the reference sequence set.

Raw sequencing reads were quality-filtered, adapter-trimmed, and merged to reconstruct full-length amplicon sequences. Reads containing the expected constant regions were retained. UMIs were extracted to collapse PCR duplicates and generate UMI-corrected sequence counts. To construct a non-redundant reference library, input 3′UTR sequences of 120–140 nt were retained and clustered at 98% sequence identity using CD-HIT. Reads from each cellular sample were mapped to the reference library using MMseqs2, with a minimum sequence identity of 98%. UMI counts were then aggregated for each sequence and normalized across samples.

The decay of each mRNA sequence was modeled using a mono-exponential function. The corresponding half-life was calculated as t₁/₂ = ln(2)/k, with the mean half-life normalized to 10 hours. Raw sequencing data are available in the NCBI BioProject database under accession number PRJNA1447740. The NGS data processing pipeline is available at https://github.com/YumGao/MPRA-QuantFlow.

### 3. Synthesis and characterization of individual mRNA candidates

Selected oligonucleotides encoding the 3′UTRs of interest were synthesized (GenScript) and cloned into a pUC57 plasmid between the d2EGFP coding sequence and the poly(A) region. Plasmid linearization and in vitro transcription (IVT) were performed as described above.^15^ For in vivo studies, IVT mRNA was further purified using oligo(dT) column chromatography (Bio-Rad).

Lipid nanoparticle (LNP)-encapsulated mRNA was prepared using a NanoAssemblr® microfluidic mixer (Precision Nanosystems). ALC0315 (SINOPEG), DSPC (AVT), cholesterol (AVT), and ALC0159 (SINOPEG) were mixed at a molar ratio of 47.4:10:40.8:1.8. The mRNA was diluted in citric acid buffer to a final concentration of 100 ng/μL. The lipid and aqueous phases were mixed at a volume ratio of 1:3 (lipid:aqueous) at a total flow rate of 5 mL/min. The resulting LNPs were dialyzed overnight against 10 mM Tris buffer using a Slide-A-Lyzer® Dialysis Cassette G2 (Thermo Fisher Scientific). mRNA encapsulation efficiency was determined using the Quant-iT™ RiboGreen™ RNA Assay Kit (Invitrogen), according to the manufacturer’s instructions. mRNA integrity was assessed using an Agilent Fragment Analyzer 5200.

### 4. Time-resolved analysis of reporter expression by live-cell imaging

HEK293T cells were seeded at 2 × 10⁴ cells per well in 96-well plates and transfected with 20 ng of mRNA using Lipofectamine MessengerMAX. GFP expression was monitored using an Incucyte Live-Cell Imaging System (Sartorius). Cells were maintained in DMEM supplemented with 10% fetal bovine serum (FBS) and 1% penicillin/streptomycin (P/S) under 5% CO₂. Images were acquired from 2 to 74 hours after transfection. Fluorescence intensity was quantified as total green object integrated intensity (GCU × μm²/image). Cumulative GFP expression over the observation period was calculated as the area under the curve (AUC).

### 5. Flow cytometric quantification of reporter expression

HEK293T cells were seeded at 2 × 10⁴ cells per well in 96-well plates and transfected with 20 ng of mRNA using Lipofectamine MessengerMAX. Cells were collected at 3, 24, 48, and 72 hours after transfection. GFP expression was measured using an Agilent NovoCyte flow cytometer. Reporter expression was quantified by multiplying the percentage of FITC-positive cells by the mean fluorescence intensity (MFI). Cumulative GFP expression was calculated as the AUC across the measured time points.

### 6. Generation of ZCCHC14-knockout HEK293T cells

ZCCHC14-knockout HEK293T cells were generated using CRISPR-Cas9 by Cyagen. Two guide RNAs (A1: CTTAGCAGGTCTCTGTCGAT-GGG and A2: CAACACCGCTCTAGTGGTTA-AGG) were designed to remove the entire exon 2 region. The ribonucleoprotein (RNP) complex was electroporated into HEK293T cells. Single-cell colonies were isolated by limited dilution. Genomic regions flanking or including exon 2 were amplified by PCR. A homozygous clone (1G1) was identified and confirmed by Sanger sequencing.

### 7. Luciferase-based assessment of mRNA expression

For in vitro luciferase assays, HEK293T cells were seeded at 2 × 10⁴ cells per well in 96-well white plates and transfected with 20 ng of mRNA using Lipofectamine MessengerMAX. At 3, 24, 48, and 72 hours after transfection, cells were lysed using the substrate provided in the Bright-Lite® Plus Luciferase Assay System (Vazyme). Luminescence was measured immediately using a BioTek Synergy LX Multimode Reader (Agilent), with the gain and detection height set to 100 and 1 mm, respectively.

For in vivo bioluminescence imaging, BALB/c mice were intravenously injected with 10 μg of ALC0315 LNP-encapsulated firefly luciferase mRNA. At the indicated time points, mice received an intraperitoneal injection of D-luciferin potassium (150 mg/kg; MeilunBio). Bioluminescence imaging was performed 5 minutes after substrate administration using an IVIS Spectrum Imaging System (PerkinElmer). Total flux in the chest region was recorded. All animal procedures were reviewed and approved by the Institutional Animal Care and Use Committee (IACUC) at Novopathway (Approval No. P03250902AN1).

### 8. Quantification of human erythropoietin production in vitro and in vivo

For in vitro hEPO expression analysis, HEK293T cells were seeded at 1.5 × 10⁵ cells per well in 24-well plates and transfected with 100 ng of mRNA using Lipofectamine MessengerMAX. Culture supernatants were collected and replaced at 3, 24, 48, 72, 96, 120, and 144 hours after transfection. hEPO concentrations were measured using a Human EPO ELISA Kit (Elabscience) after 200-fold dilution of the samples.

For in vivo studies, BALB/c mice were intravenously injected with 5 μg of ALC0315 LNP-encapsulated human EPO mRNA. Serum samples were collected at the indicated time points (days 1–5 and day 8 after administration). Serum hEPO concentrations were determined by ELISA. Samples collected on days 1–5 were diluted 200-fold, whereas day 8 samples were diluted 20-fold. All animal procedures were reviewed and approved by the IACUC at Novopathway (Approval No. P03260128AN1).

## Results

### 1. Identification of stabilizing 3’UTRs using a massive parallel workflow

To systematically identify sequence elements that enhance mRNA stability, we constructed a random, m1ψ-modified mRNA library comprising over 10^6^ unique 3’UTRs using a simple and cost-effective degenerate oligonucleotide synthesis strategy. The synthetic mRNA library was transfected into HEK293T cells, which were then harvested at four time points. Total RNA was extracted, and a cDNA library was amplified to recover the synthetic sequences. NGS was subsequently performed to quantify the abundance of each sequence at each time point, enabling the calculation of their relative half-lives. Candidate sequences exhibiting the highest half-lives were individually synthesized and transfected into HEK293T cells, where GFP expression was monitored by live-cell imaging to validate their stabilizing activity. Finally, the underlying mechanism of stabilization was investigated, and the stabilizing activity was further validated *in vivo* (Figure 1).

**Figure 1.**
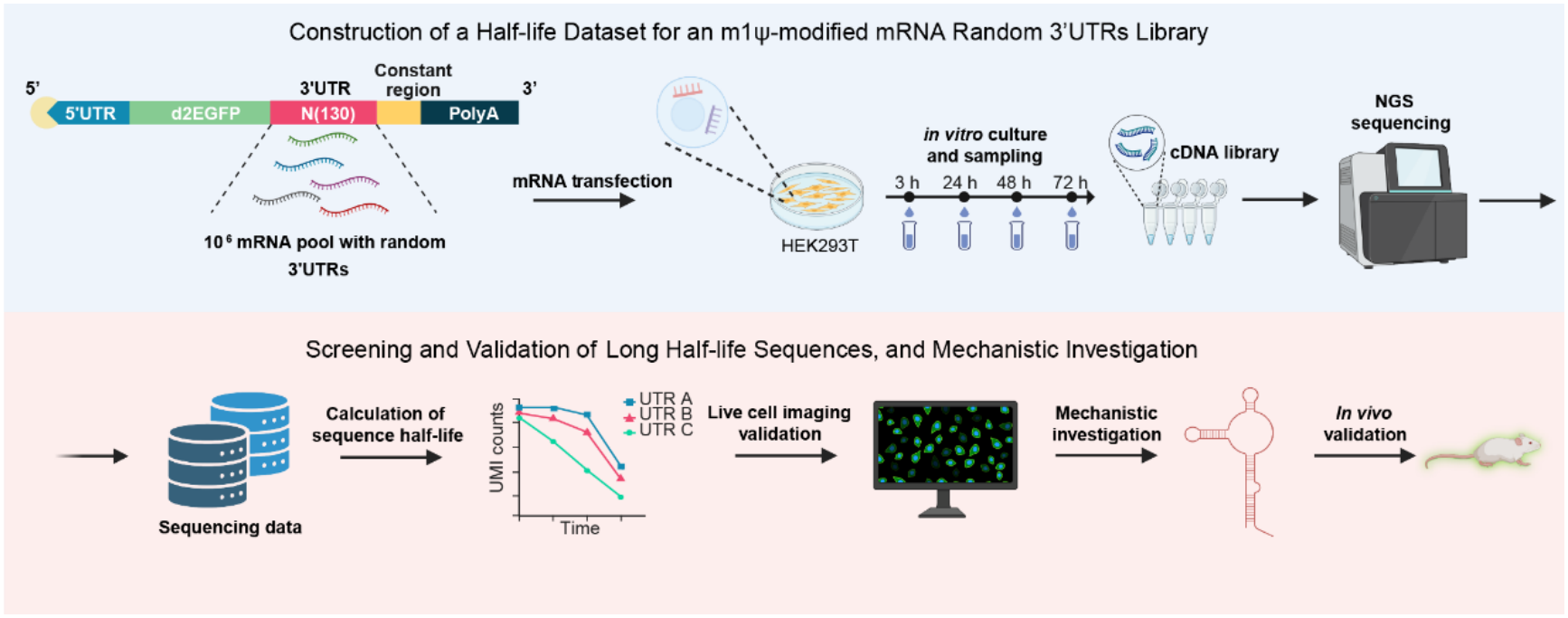
Workflow of stabilizing 3’UTR identification. m1ψ modified mRNA library containing random artificial 3’UTRs originated from degenerate oligonucleotides of 130 nt consecutive N. mRNAs were capped and polyadenylated, with fixed 5’UTR (70 nt) and d2EGFP coding region (843 nt). A constant region (22 nt) was included between 3’UTR and poly (A), allowing the reverse transcription of library mRNAs. HEK293T cells were transfected with the mRNA library and sampled at 3, 24, 48 and 72 hours post-transfection in triplicates. Library mRNAs were retrieved from cell lysates, reverse-transcribed and PCR amplified to obtain cDNA library ready for NGS. Sequencing data was processed and half-life was determined using an exponential decay model. 3’UTRs were ranked according to their stability. To validate candidate stabilizing 3’UTRs, modified mRNA containing top-ranked 3’UTRs were individually synthesized and transfected into HEK293T cells. The expression of d2EGFP was monitored by live cell imaging. For validated 3’UTRs, their stabilizing mechanism was studied and further investigated *in vivo*.

### 2. MPRA results reveal post-transcriptional regulatory features

The random library achieved a diversity of 8 × 10⁶, with editing distances predominantly ranging between 60% and 80% (Figure S1A), indicating high sequence heterogeneity. To identify sequences with high stability, the mRNA library was transfected into HEK293T cells and retrieved at 4 different time points (3, 24, 48 and 72 hours). The recovered RNA sequence diversity remained high across all time points, although it gradually decreased over time, consistent with progressive degradation of unstable transcripts (Figure 2A). Consistently, UMI counts shifted downward over time, with median UMI counts decreasing from 6.6 at 3 hours to 2.2 at 72 hours (Figure 2B). Cellular mRNA library stability quantification returned 95% recovery of the reference library. After filtering out sequences with extremely low UMI counts at any time point, 5 × 10⁵ sequences were retained for downstream analysis. The relative half-life of each sequence was determined by fitting read counts to an exponential decay model. The half-life distribution of the majority of sequences followed a near-normal distribution centered around approximately 10 hours (Figure 2C). We identified several sequences with half-lives exceeding the mean by 1.5-fold. Notably, the most stable sequence (3′UTR-N8) displayed a 2.2-fold longer half-life compared with the average (Figure 2D).

**Figure 2.**
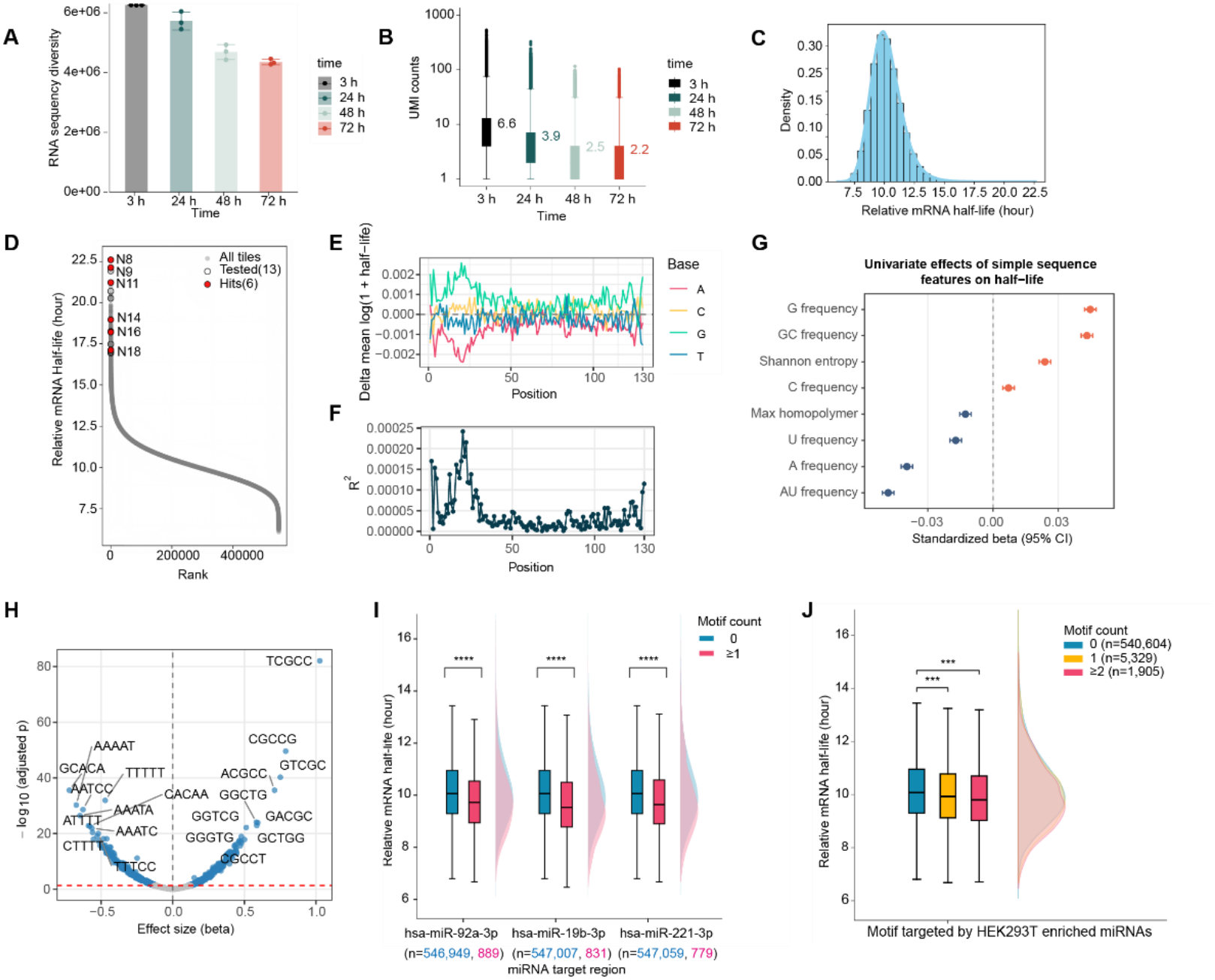
Stability quantification results revealed post-transcriptional regulatory features. (A) Diversity of synthetic mRNA sequences recovered at the indicated time points after transfection. Each time point includes three biological replicates, data are presented as mean +/− SD. (B) Distribution of UMI counts for synthetic mRNA molecules across time points. Box plots show the median and interquartile range, with the lower and upper hinges corresponding to the first and third quartiles, respectively; whiskers extend to the most extreme values within 1.5 times the interquartile range. Numbers indicate the mean UMI count at each time point. (C) Histogram showing the distribution of fitted half-lives for synthetic mRNA sequences. (D) Sequences ranked by relative mRNA half-life. (E) Positional effects of nucleotide identity on mRNA half-life across positions 1-130 of the synthetic sequence. The y axis shows the mean change in log-transformed half-life associated with each nucleotide at each position. (F) Position-wise explanatory power of nucleotide identity for mRNA half-life, shown as R² value across positions 1-130. (G) Univariate effects of simple sequence features on mRNA half-life. Points indicate standardized regression coefficients, and error bars indicate 95% confidence intervals. (H) Effects of 5-mer motifs on mRNA half-life. Each point represents a 5-mer motif, with effect size shown on the x axis and adjusted significance shown on the y axis. (I) miRNA targeting sites endowed destabilizing features. Sequences harboring motives complementary to miRNA seed region were extracted. Their distribution of half-life was compared to the rest of the library. Statistical analysis was performed using Kurskal-Wallis test. ****: P<0.0001. (J) The accumulative effects of miRNA targeting sites. Sequences containing one or two top 10 most enriched miRNA targeting sites in HEK293T were separated and analyzed, including miR-10a-5p, miR-92a-3p, miR-10b-5p, miR-19b-3p, miR-7-5p, miR-148a-3p, miR-221-3p, miR-103a-3p, miR-19a-3p and miR-30d-5p. Statistical analysis was performed using Mann–Whitney U test followed by Bonferroni correction. ****: P<0.0001.

We next examined sequence features associated with mRNA stability. Single-nucleotide analysis across positions 1-130 revealed position-dependent effects of nucleotide identity on half-life, with the strongest explanatory signal concentrated near the 5′ region of the randomized sequence (Figure 2E, 2F). Feature-level regression further showed that G frequency, GC frequency and Shannon entropy were positively associated with half-life, whereas AU frequency, A frequency, U frequency and maximum homopolymer length were negatively associated with half-life (Figure 2G). Consistent with these trends, GC-rich sequences tended to have longer half-lives, AU-rich sequences tended to have shorter half-lives and sequence complexity showed a weak positive association with stability (Figure S1B). Analysis of 5-mer motifs further identified sequence motifs with strong stabilizing or destabilizing effects, suggesting that local sequence context contributes to post-transcriptional stability regulation (Figure 2H).

Sequences harboring known destabilizing elements, such as target sites for miRNAs enriched in HEK293T cells, showed significantly shorter half-lives (Figure 2I). A single-nucleotide mutation within the target region abolished this destabilizing effect (Figure S1C). Furthermore, transcripts harboring multiple target sites for the top 10 most abundant miRNAs in HEK293T cells showed cumulative reductions in stability, indicating additive regulatory effects (Figure 2J).^16^ Collectively, these results demonstrate that stability quantification using this synthetic library reliably captures known post-transcriptional regulatory features and enables systematic identification of sequence determinants that modulate mRNA half-life.

### 3. 3’UTR improves cumulative expression of reporter mRNA in different cell lines

To validate the identified stabilizing 3′UTR candidates, we generated reporter mRNAs carrying identical 5′UTR, d2EGFP coding sequence, and a segmented 110-nt poly (A) tail, with variable 3’UTRs including candidate 3′UTRs (NX), control 3’UTRs derived from the Nanoribo RSV vaccine (NR), BNT162b2 (BNT) and mRNA-1273 (MOD), respectively (Figure 3A).^17,18^ An unstable control was generated by inserting four AU-rich elements (AREs) into the 3′UTR of NR. ^19^

**Figure 3.**
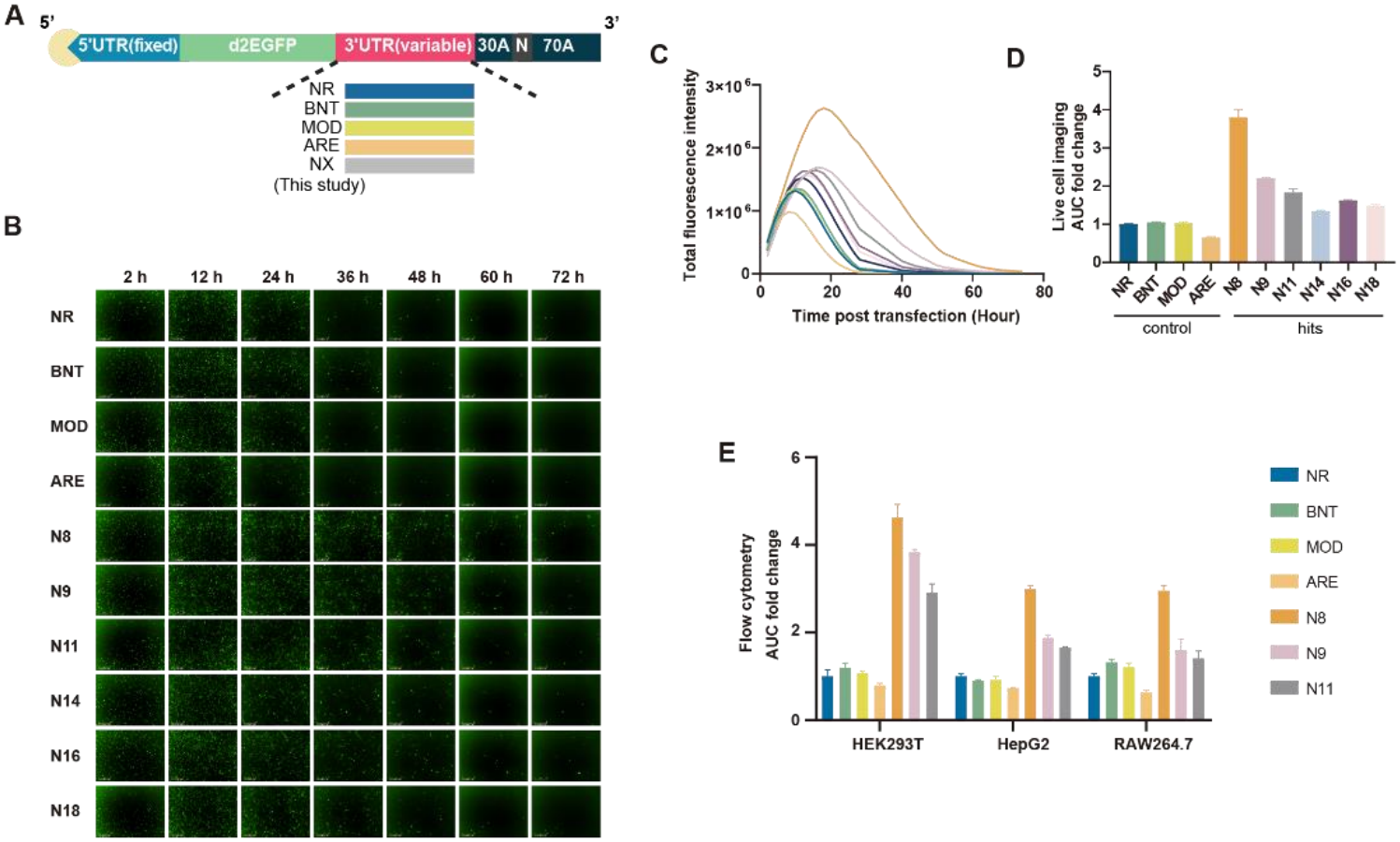
3’UTR improved cumulative expression of d2EGFP mRNA in cell lines. (A) Illustration of d2EGFP mRNA construction. (B-D) Stabilizing 3’UTR identified in live cell imaging screen. HEK293T cells were transfected with d2EGFP mRNA. Green fluorescent cells were monitored by live cell imaging. The images (B) and total fluorescence intensity (GCU x μm^2^/image) over time (C) are shown. AUC mean ± SD in (C) were quantified and AUC fold changes normalized to NR control are shown in (D). (E) 3’UTR stabilized d2EGFP mRNA in different cell lines. Cells were transfected with d2EGFP mRNA and fluorescence was quantified at 3, 24, 48 and 72 hours post-transfection by flow cytometry. The bar charts show the fold change of AUC mean ± SD.

Using live-cell imaging, we identified six stabilizing 3′UTRs that increased cumulative d2EGFP expression by approximately 1.5- to 4-fold over 72 hours compared with benchmark controls. Notably, the increase in green fluorescence intensity reached up to 30-fold at 48 hours post-transfection (Figure 3B–3D and Figure S2A, S2B). The top 3 hits, namely N8, N9 and N11, also increased cumulative expression in HEK293T, HepG2 and RAW264.7 cells according to flow cytometry analysis, although the magnitude varied by cell line (Figure 3E and Figure S2C). Collectively, these results demonstrate that the identified 3′UTRs confer improved cumulative protein expression compared with industrial benchmarks, probably attributed to their stabilizing effects on transcripts.

### 4. Characterization of stabilizing 3’UTRs

To investigate the mechanism underlying the stabilizing activity of our candidate 3′UTRs, we fixed the N8 3′UTR while substituting the original 5′UTR (NR-1) with another in-house 5′UTR (NR-2), as well as the 5′UTRs from BNT162b2 (BNT) and mRNA-1273 (MOD) (Figure 4A). Notably, none of these 5′UTR substitutions reduced d2EGFP expression over 72 hours; instead, a modest increase in expression was observed (Figure 4B, 4C). These results indicate that the stabilizing effect of N8 is largely independent of the 5′UTR.

**Figure 4.**
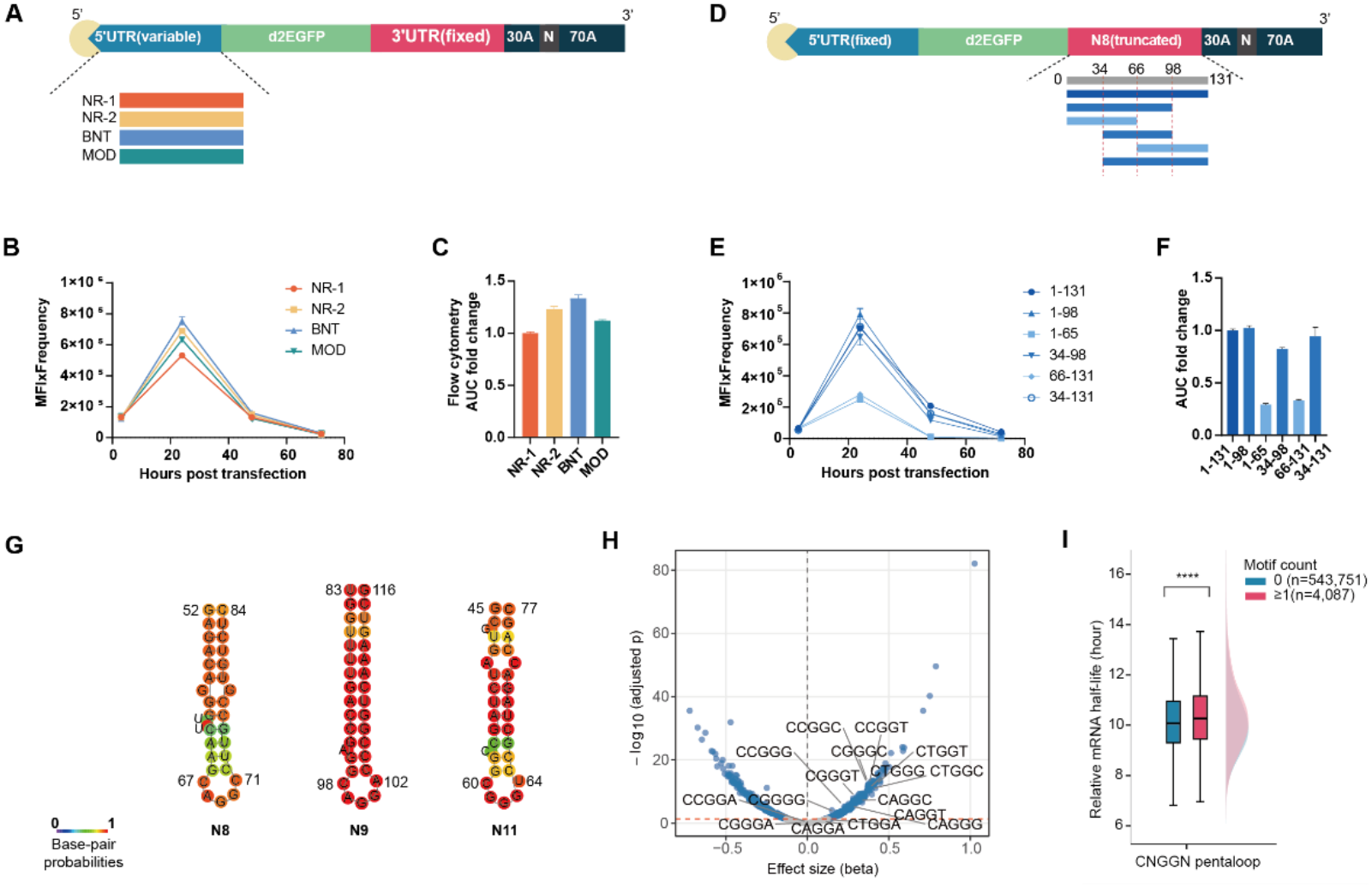
Characterization of stabilizing 3’UTRs. (A-C) Stabilizing 3’UTR are applicable for different 5’UTRs. (A) Illustration of d2EGFP mRNA construction with variable 5’UTRs and fixed 3’UTR (N8). HEK293T cells were transfected with d2EGFP mRNA and fluorescence was quantified at 3, 24, 48 and 72 hours post-transfection by flow cytometry. The product of GFP^+^ cells percentage and MFI (mean ± SD) was plotted in line graph (B). The fold change of AUC mean ± SD is shown in bar chart (C). (D-F) Sensitivity of stabilizing 3’UTR upon sequence truncation. (D) Illustration of d2EGFP mRNA construction with fixed 5’UTRs and truncated 3’UTRs (N8). HEK293T cells were transfected with d2EGFP mRNA and fluorescence was quantified at 3, 24, 48 and 72 hours post-transfection by flow cytometry. The product of GFP^+^ cells percentage and MFI (mean ± SD) was plotted in line graph (E). The fold change of AUC mean ± SD is shown in bar chart (F). (G) CNGGN stem-loop in stabilizing 3’UTRs. Secondary structures of N8, N9 and N11 were predicted by RNAfold, shown with colors representing base-pair probabilities. (H) Effects of CNGGN motifs on mRNA half-life. Each point represents a 5-mer motif, with effect size shown on the x axis and adjusted significance shown on the y axis. (I) CNGGN pentaloop acts as a key feature for stability. Sequences harboring a CNGGN pentaloop were separated. Their distribution of half-life was compared to the rest of the library. Statistical analysis was performed using Kurskal-Wallis test. ****: P<0.0001.

To map the minimal stabilizing region, we generated N8 truncations by removing one quarter or half of the sequence from either the 5′ or 3′ end and compared their d2EGFP AUC fold-change with full-length N8. The 1-98 nt fragment retained comparable activity, whereas the 34-98 nt and 34-131 nt fragments showed moderately reduced expression level. In contrast, the 1-65 nt and 66-131 nt fragments completely lost stabilizing activity (Figure 4E, 4F). These results suggest that the central region (34-98 nt) of N8 is essential for stability, while the 5′-terminal region (1-34 nt) may contribute synergistically.

We next performed random mutagenesis to gradually reduce sequence identity to N8 (Table S1). A mutant with 98% identity exhibited a slight reduction in protein output, while mutants with 85–95% identity showed approximately 4 to 8 fold decrease (Figure S3A, S3B).

To gain structural insights, we analyzed the secondary structures of our stabilizing 3′UTR hits and N8 mutants using RNAfold (Figure 4G and Figure S3C, S3D). ^20^ Notably, we observed a known stabilizing motif, CNGGN pentaloop, present in N8 (67-71 nt), N9 (98-102 nt) and N11 (60-64 nt), each associated with a long base-paired stem (>10 bp). In the destabilized N8 mutants, this CAGGC pentaloop was either absent (1-65 nt) or structurally rearranged (66-131 nt and the 95% identity). Additionally, a short stem-loop in N8 (14-40 nt), may contribute to the synergistic stabilizing effect observed for the 1-34 nt region. However, concatenating N8 and N9 into a single 3′UTR failed to further enhance expression, despite preserving both CNGGN pentaloop structures (Figure S3E–S3H).

The CNGGN pentaloop is recognized by zinc finger CCHC-type containing 14 (ZCCHC14), which recruits the non-canonical poly (A) polymerases TENT4A and TENT4B to stabilize target RNAs via mixed tailing.^14,21^ In agreement with this mechanism, CNGGN-containing sequences emerged as strong positive-effect motifs in our library (Figure 4H), and sequences carrying the CNGGN pentaloop were uniformly associated with elevated relative mRNA half-lives compared with motif-negative sequences (Figure 4I). Together, these findings identify the CNGGN pentaloop as a key cis-regulatory determinant of mRNA stability.

### 5. 3’UTR stabilizing is ZCCHC14/TENT4 dependent

The small-molecule HBV inhibitor RG7834 is known to destabilize HBV mRNA by blocking TENT4 activity.^22–24^ To investigate the involvement of TENT4 in our system, we treated HEK293T cells with DMSO or RG7834 throughout the stability analysis of d2EGFP reporter mRNAs. RG7834 treatment reduced cumulative reporter output of N8, N9, N11 and all functional N8 mutants to similar levels compared to benchmark controls, indicating abolishment of their stabilizing activities. (Figure 5A-5C). Interestingly, all control constructs and the destabilized mutants exhibited a noticeable increase in AUC fold change following RG7834 treatment.

**Figure 5.**
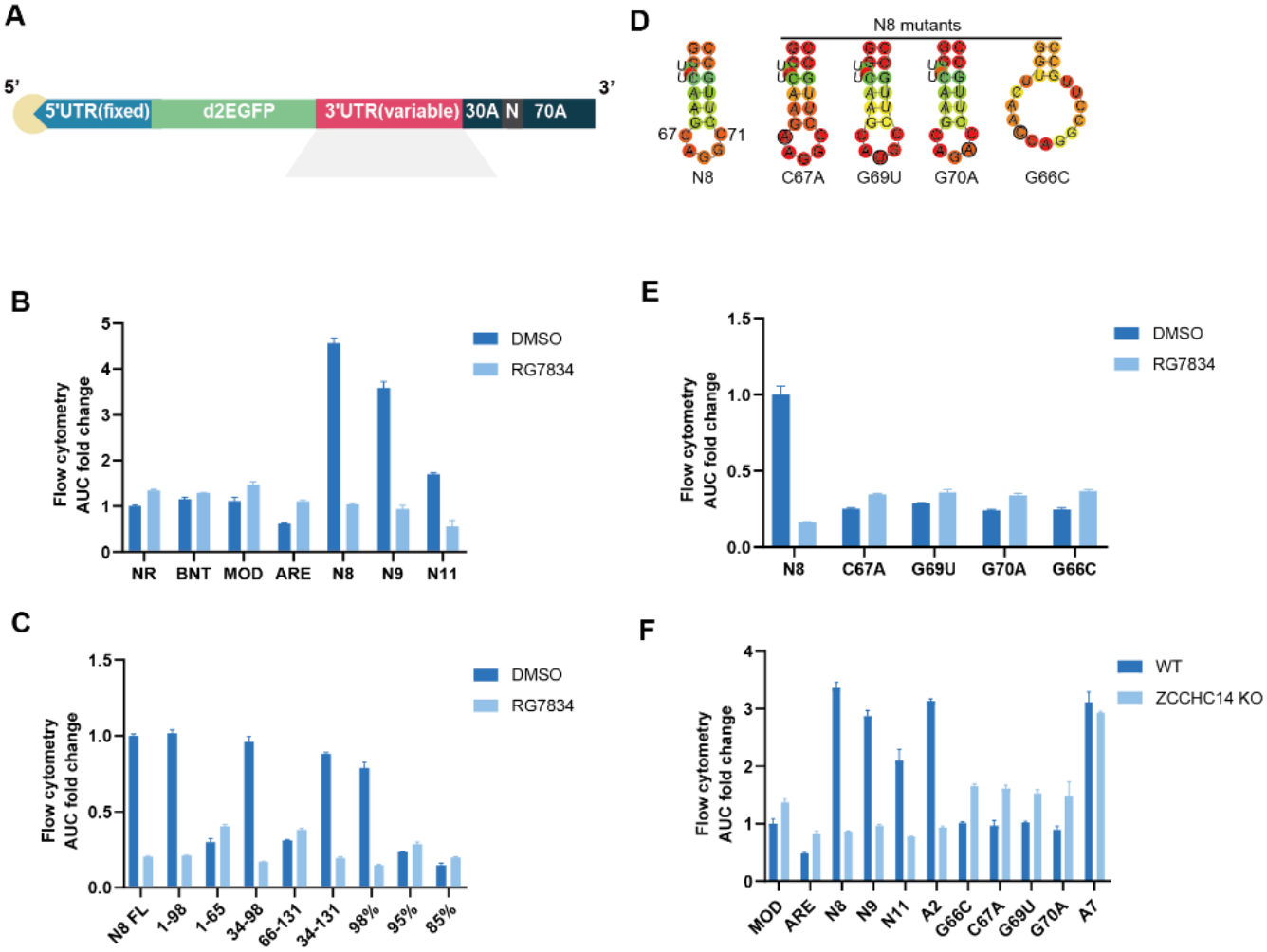
Stabilizing 3’UTRs are sensitive to TENT4 inhibition and ZCCHC14 knockout. (A) Illustration of d2EGFP mRNA construction with fixed 5’UTR and variable 3’UTRs. HEK293T cells treated with 100 μM of RG7834 or equal volume of DMSO were transfected with d2EGFP mRNA. Fluorescence was quantified at 3, 24, 48 and 72 hours post-transfection by flow cytometry. d2EGFP AUC fold change (mean ± SD) is shown in bar chart, with 3’UTRs of control and stabilizing 3’UTRs (B), or full-length N8 compared with mutants (C). (D) Secondary structures of CNGGN stem-loop predicted by RNAfold. (E) d2EGFP AUC fold change (mean ± SD) of CNGGN stem-loop mutants upon RG7834 treatment. (F) d2EGFP AUC fold change (mean ± SD) of target mRNA in wildtype or ZCCHC14-knockout HEK293T.

We next generated N8 mutants with single-nucleotide substitutions designed either to disrupt the CNGGN motif without altering secondary structure, or to enlarge the pentameric loop by breaking the adjacent G-C base pair (Figure 5D). As expected, these mutants lost stability under DMSO treatment. However, their AUC fold-change was slightly increased in RG7834-treated cells, reaching approximately twofold that of N8 (Figure 5E).

To further confirm the stabilizing mechanism is ZCCHC14 dependent, we evaluated d2EGFP expression in a ZCCHC14-knockout HEK293T cell line (Figure S4). As controls, we included the A2 3′UTR, a positive control derived from Tibetan frog HBV that contains a CCGGU pentaloop and stabilizes m1ψ-modified mRNA via the ZCCHC14/TENT4 axis in most cell lines; and the A7 3′UTR, a negative control from *Melegrivirus A* that stabilizes mRNA *in vitro* and *in vivo* independently of ZCCHC14 and lacks a CNGGN motif.^14^ In the absence of ZCCHC14, sequences containing a CNGGN stem-loop lost stability, exhibiting AUC fold changes those were 1.5- to 2-fold lower than those lacking the CNGGN pentameric loop (Figure 5F). This result is consistent with their behavior following RG7834-mediated TENT4 inhibition.

Taken together, these results demonstrate that the CNGGN stem-loop motif is essential for the stabilizing activity of our identified 3′UTRs. This motif specifically recruits TENT4 through ZCCHC14, thereby conferring mRNA stability via mixed tailing. In the absence of ZCCHC14, the CNGGN pentaloop may engage alternative factors that either suppress mRNA expression or further destabilize the transcript.

### 6. Stabilizing 3’UTR extended mRNA expression *in vivo*

To evaluate whether the stabilizing effect of candidate 3′UTRs generalizes to other coding sequences, we replaced d2EGFP with firefly luciferase and evaluated the constructs in HEK293T (Figure 6A). Similar stabilizing effects on luciferase activity over time was observed (Figure 6B, 6C). To assess mRNA stability *in vivo*, LNP-encapsulated luciferase mRNA was administered to mice, and bioluminescence was monitored over six consecutive days using IVIS imaging (Figure 6D). As expected, bioluminescence localized primarily to the liver (Figure 6D). The mean bioluminescence signal in the N8 group exceeded that of the MOD control group starting from day 1, while the N9 and N11 groups surpassed the MOD control from day 2 onward, maintaining approximately 1.5-fold higher signals throughout the remaining time points (Figure 6E).

**Figure 6.**
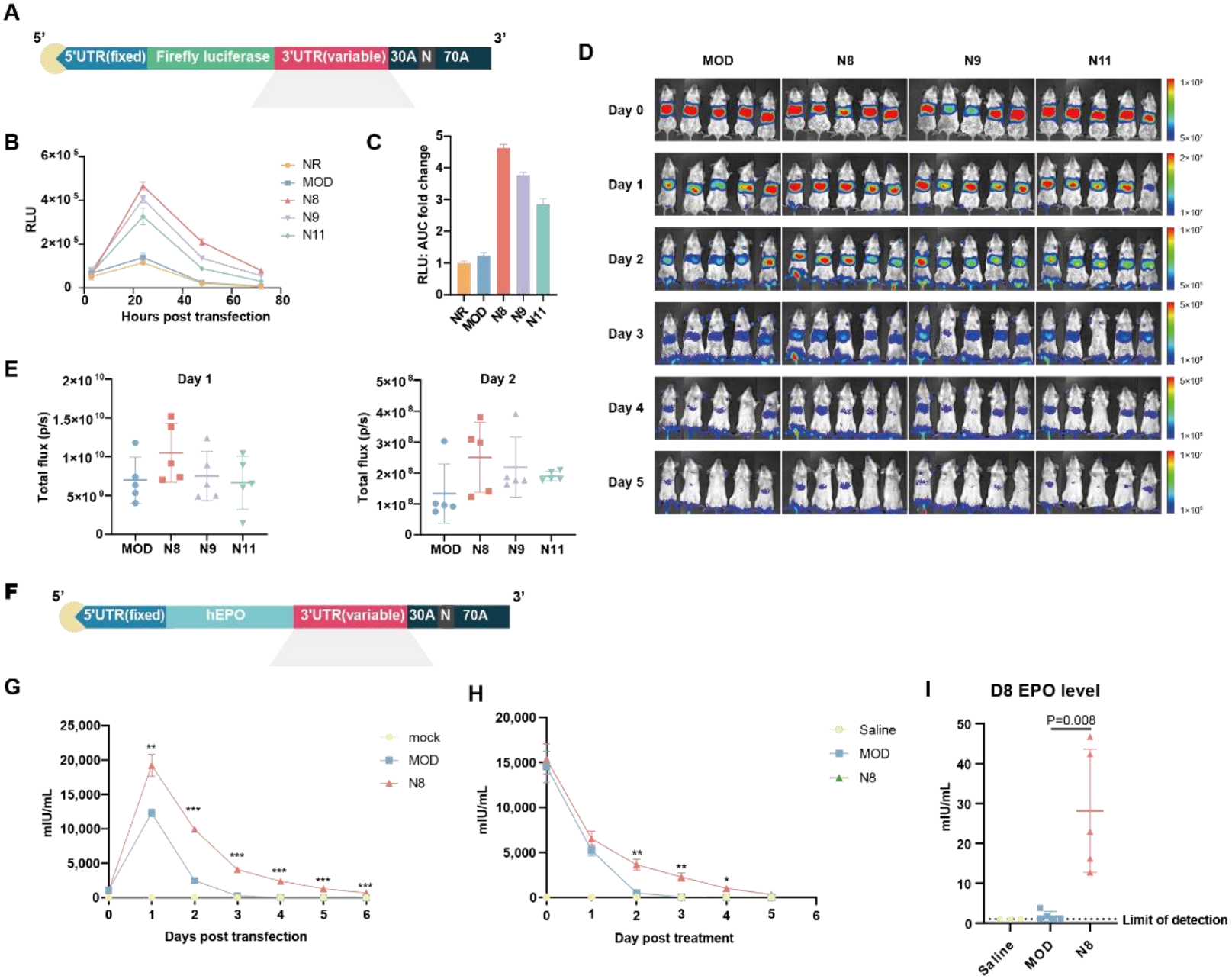
Stabilizing 3’UTR extended mRNA expression *in vivo*. (A-E) Stabilizing 3’UTR boosted firefly luciferase *in vitro* and *in vivo*. (A) Illustration of firefly luciferase mRNA construction with fixed 5’UTR and variable 3’UTRs. HEK293T cells were transfected with firefly luciferase mRNA. Relative luminescence (RLU) of cell lysates was quantified at 3, 24, 48 and 72 hours post-transfection (B). The fold change of AUC mean ± SD is shown in bar chart (C). Firefly luciferase mRNA was encapsulated in LNP and administrated in mice (n=5) via tail veil injection. IVIS images were taken from day 0 (6 hours) to day 5 post administration (D). Total flux (photon/second) is shown (E). (F-I) N8 stabilized hEPO expression *in vitro* and *in vivo*. (F) Illustration of EPO mRNA construction with fixed 5’UTR and variable 3’UTRs. HEK293T cells were transfected with hEPO mRNA. Cell supernatants were collected from day 0 (3 hours) to day 6 post transfection. hEPO level (mean ± SD) was determined by ELISA (G). hEPO mRNA was encapsulated in LNP and administrated in mice (n=5) via tail veil injection. hEPO level (mean ± SD) was determined from serum collected from day 0 (6 hours) to day 6 (H), and on day 8 (I) post administration. Statistical analysis was performed using multiple t tests and Mann-Whitny test (Day 8). *: P<0.05, **: P<0.01, ***: P<0.001.

To determine whether N8 also stabilizes mRNA encoding a secreted protein, we replaced the coding region with human EPO (Figure 6F). *In vitro*, N8 markedly increased hEPO secretion, with levels rising from day 1 and reaching approximately 60-fold higher than the MOD control by day 4. In contrast, EPO levels in the control group declined below the detection limit by day 5 (Figure 6G). Consistent with these findings, LNP-formulated N8 mRNA significantly elevated serum hEPO levels *in vivo*, with approximately 60-fold higher expression observed on day 3 compared with the control (Figure 6H). On day 8, serum hEPO remained detectable in the N8 group when samples were analyzed at a lower dilution (Fig. 6I). These findings demonstrate prolonged protein production across reporter systems and support the functional utility of N8.

## Discussion

Base modifications such as m1ψ are widely incorporated into therapeutic mRNAs to mitigate innate immune activation.^25^ However, these modifications can also alter RNA secondary structure, potentially affecting the recruitment of regulatory proteins. Consequently, certain UTR elements that are functional in unmodified mRNAs may not retain their activity in modified contexts, limiting their applicability in therapeutic settings.^14^ Therefore, directly identifying stabilizing 3′UTRs within a modified mRNA library represents a straightforward and functionally relevant approach. Our results support the feasibility of this strategy at scale. Despite the high initial library diversity, sequence complexity remained substantial across the degradation time course, and the high recovery of the reference library indicates that the platform can robustly quantify stability in a chemically modified synthetic mRNA context.

The ability to control mRNA stability is particularly relevant to immunological applications of mRNA technology. For example, mRNA vaccines rely on efficient and sustained antigen production to support antigen presentation and the development of adaptive immune responses. Similarly, mRNA-based approaches for immune cell engineering require reliable protein expression to achieve the intended cellular effects. Although the present study did not directly evaluate antigen presentation or immune responses, the screening platform provides a strategy for identifying regulatory sequences that can improve the duration of protein expression from chemically modified mRNA. This may support future development of mRNA-based vaccines and immunotherapeutic applications.

Previous efforts to identify stabilizing 3′UTRs have largely relied on sequences derived from natural species. For instance, BioNTech identified highly stable 3′UTR elements from human dendritic cell mRNAs through six rounds of sequential selection, ultimately generating the 3′UTR used in their commercial COVID-19 vaccine by concatenating two stabilizing elements.^13^ Jung and colleagues performed a comprehensive screen across viral genomes to identify TENT4-regulated stabilizing 3′UTRs that confer superior stability compared with eukaryotic sequences.^14,26^ Morrow and colleagues substantially improved mRNA half-life using machine learning designed 3’UTRs, based on training datasets from genomic sequences or synthetic libraries, in which stabilizing motifs were engrafted into stable 3’UTR backbones.^27^ In this study, we identified stabilizing 3′UTRs from a large, random, modified mRNA library. Our artificial 3’UTRs harbor a previously characterized CNGGN stem-loop that promotes mRNA stability through a ZCCHC14/TENT4 dependent mechanism. Notably, these specific stabilizing motifs have not been found in any natural species. More broadly, the near-normal half-life distribution observed across the library, together with the emergence of a small subset of markedly stabilized outliers such as 3′UTR-N8, suggests that synthetic sequence space contains rare but highly functional regulatory solutions that would be difficult to uncover through searches restricted to natural transcriptomes.

An important feature of our approach is that the screening process is performed directly in the context of chemically modified mRNA rather than relying solely on sequence information from natural transcripts. The combination of a randomized sequence library, time-resolved cellular sampling, UMI-based sequencing, and quantitative half-life analysis provides a scalable framework for evaluating regulatory sequences under defined experimental conditions. Importantly, the workflow connects high-throughput sequence discovery with individual functional validation, allowing candidate elements to be evaluated beyond their computational or sequencing-based scores. This strategy may also be adapted to investigate other regulatory regions or sequence features in mRNA molecules.

Mechanistically, our results support a model in which the CNGGN stem-loop motif recruits ZCCHC14, which in turn engages the noncanonical poly (A) polymerases TENT4A and TENT4B to stabilize mRNA through mixed tailing. TENT4A (PAPD7) and TENT4B (PAPD5) are two paralogs that extend poly (A) tails by incorporating non-adenosine residues, thereby protecting transcripts from deadenylation by the CCR4-NOT complex.^28^ ZCCHC14 contains a sterile alpha motif (SAM) domain that specifically recognizes CNGG or CNGGN loop^29^. By complexing TENT4 in the cytosol, ZCCHC14 acts as an essential cofactor that stabilizes viral RNAs through this post-transcriptional regulatory element.^21,23^ Interestingly, this same motif can recruit the VTS1 protein in *Saccharomyces cerevisiae* via its SAM domain, leading to CCR4-dependent transcript destabilization.^29^ ZCCHC2, a paralog of ZCCHC14 that lacks the SAM domain and therefore does not bind this motif, also contributes to TENT4-mediated stabilization by recognizing a distinct two-hairpin structure.^26^ Besides, there are unknown factors that may bridge TENT4 with stabilizing 3’UTR motifs.^14^ A latest study revealed canonical poly(A) polymerases (PAPγ/α) mediated cytoplasmic polyadenylation, providing a rare but distinct mechanism.^30^ This study also identified that CNGG-type elements are most widely distributed across all six viral families, suggesting this simple and short motif is easy to evolve. ^30^ Our identification of CNGG-type stabilizing 3′ UTRs from random sequences provides experimental support for this hypothesis.

Our broader feature analyses further suggest that mRNA stability in this system is not specified by a single motif alone. Instead, it is shaped by local sequence context, including nucleotide composition, sequence complexity and positional effects, with the strongest explanatory signal concentrated near the 5′ side of the randomized region. These observations are consistent with a model in which motif recognition is modulated by surrounding sequence features that influence local RNA structure and accessibility.^31^

Given that the poly (A) tail is critical for both mRNA stability and translation, an elongated tail may enable the recruitment of extra cytoplasmic poly (A)-binding proteins (PABPCs), thereby facilitating translation.^32^ Notably, the IVT mRNAs used in this study incorporate a segmented poly (A) tail containing a non-adenosine linker that divides the tail into 30A and 70A segments, a design that confers increased plasmid stability during industrial manufacture.^33^ Our results confirm that the stabilizing 3’UTRs that operating through the ZCCHC14/TENT4 mechanism are functional in the context of a segmented poly (A) tail and therefore well suited for pharmaceutical applications.

In conclusion, we developed a scalable screening platform for identifying and characterizing stabilizing 3′UTRs directly in chemically modified mRNA. By integrating randomized library screening, UMI-based sequencing, quantitative stability analysis, and functional validation, this approach provides a systematic framework for mRNA regulatory sequence engineering. The identified artificial 3′UTRs promote sustained protein expression through structural features associated with ZCCHC14/TENT4-dependent mixed tailing. Beyond improving mRNA expression, this platform may provide a useful tool for developing more effective mRNA-based vaccines and immunotherapeutic strategies, where the duration and level of antigen or therapeutic protein expression can influence biological outcomes. Further studies will be needed to determine how these optimized sequences affect antigen presentation and immune responses in relevant immunological models.

A limitation of this study is that the diversity of the random library was substantial, which may have precluded robust read counts for each individual sequence, particularly at late time points. Incorporation of a fine screening step using a synthetic mRNA library enriched for candidate sequences identified from the initial random library could further enhance the identification of high-stability 3′UTRs.

## Data availability statement

Raw sequencing data have been deposited in the NCBI BioProject database under accession number PRJNA1447740. The NGS data processing pipeline is available on GitHub at https://github.com/YumGao/MPRA-QuantFlow. Synthetic mRNA gene sequences are listed in Table S1.

## Acknowledgements

We thank Professor Liang He, Professor Qin Chen, and Dr. Lang Yu from School of Computer Science and Technology, East China Normal University for their help with the data analysis.

## Author contributions

Z.Q., W.W. and J.Z. conceived the project. S.Z. designed and coordinated the work. S.Z., X.S. and X.D. conducted cell-based assays. Y.G., H.L. and Z.C processed NGS data and performed mRNA stability analysis. J.W., X.S. and C.G manufactured mRNAs. S.F. manufactured LNP-formulated mRNAs. J.C. performed mRNA characterization assays. S.Z. Y.G. H.L. and M.G. wrote the manuscript with input from the other authors. All authors reviewed and approved the final manuscript.

