## Supplemental figures for "A massively parallel screening platform for engineering stabilizing 3′UTRs in chemically modified mRNA"

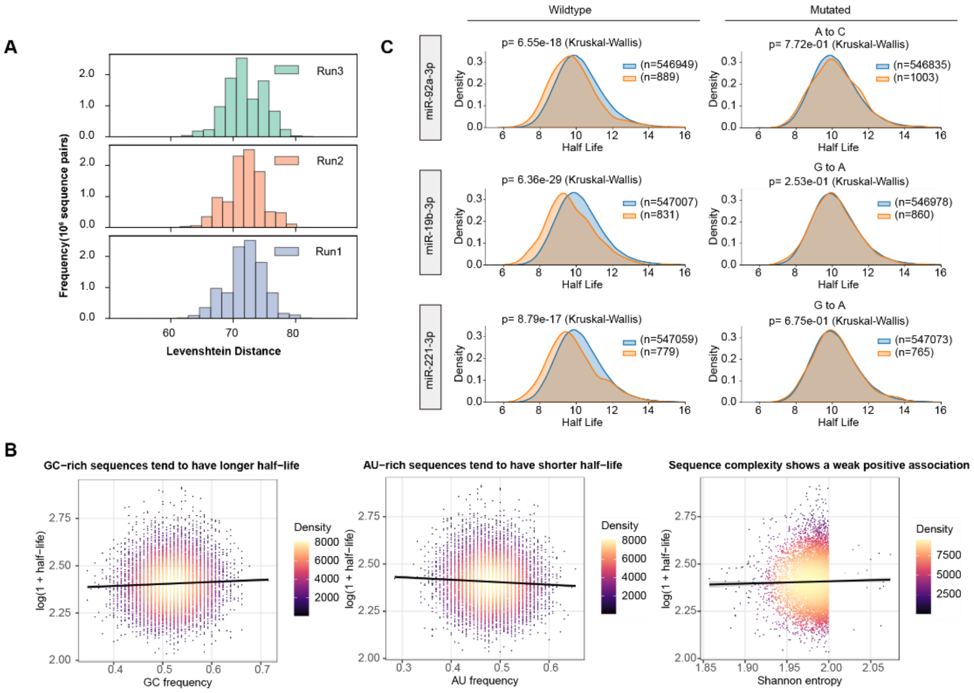



Figure S1. Stability quantification results revealed post-transcriptional regulatory features. **(A)** The diversity of random mRNA library. $10^6$ sequences were randomly selected with 3 independent runs. The value of Levenshtein Distance was shown. **(B)** Relationships between simple sequence features and mRNA half-life. The fitted half-life of each sequence, shown as log (1 + half-life), is plotted against GC frequency, AU frequency and Shannon entropy. Points are colored by local density. Black lines indicate linear regression fits with 95% confidence intervals. GC-rich sequences tend to have longer half-lives, AU-rich sequences tend to have shorter half-lives and sequence complexity, measured by Shannon entropy, shows a weak positive association with mRNA half-life. **(C)** Single-nucleotide mutation eliminates the destabilizing feature endowed by miRNA-targeting sites. Sequences containing wildtype or mutated miRNA targeting sites were separated and their distribution was overlayed with the rest populations. Statistical analysis was performed using Kurskal-Wallis test.

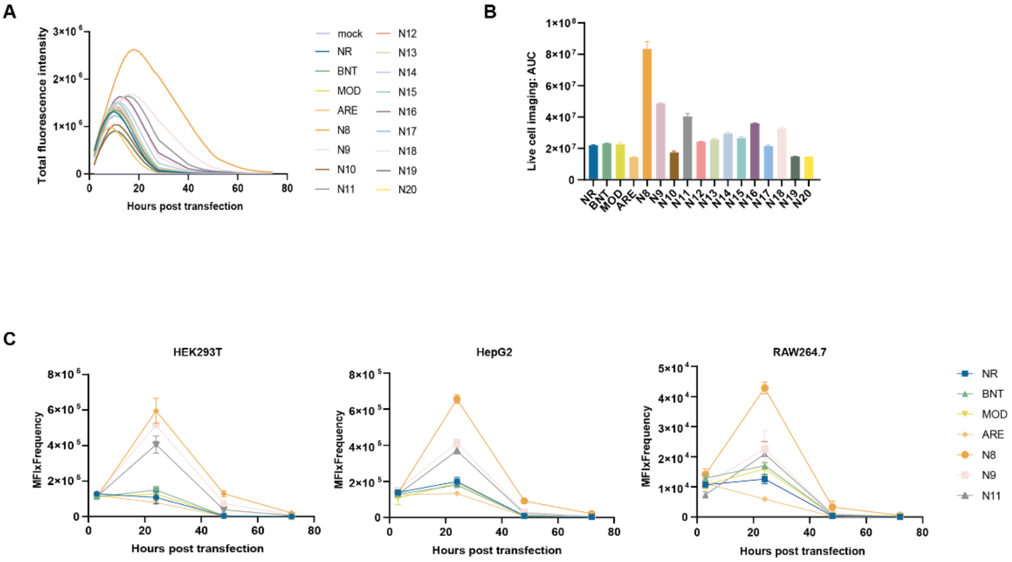


Figure S2. 3’UTR stabilized d2EGFP mRNA in cell lines. **(A-B)** Live cell imaging screening of stabilizing 3’UTR in HEK293T. Total fluorescence intensity (GCU x $μm^2$/image) mean over time (**A**) and AUC fold-change (**B**) are shown. **(C)** d2EGFP fluorescence quantified by flow cytometry in three cell lines. The product of $GFP^+$ cells percentage and MFI (mean ± SD) was plotted.

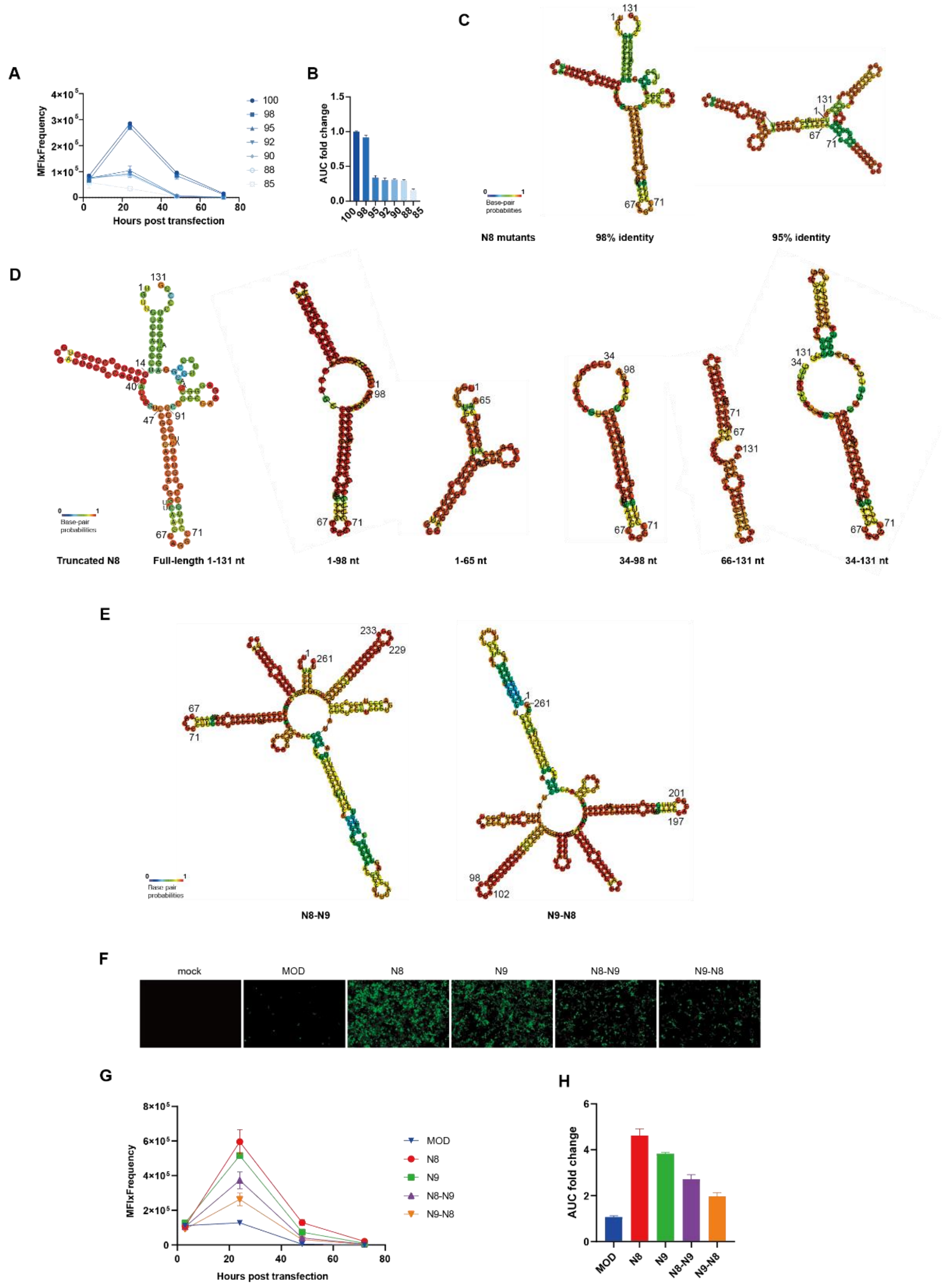


Figure S3. Structural characterization of stabilizing 3’UTRs. **(A-B)** Sensitivity of stabilizing 3’UTR upon reduced sequence identities. HEK293T cells were transfected with d2EGFP mRNA carrying 3’UTRs with a reduced sequence identity compared to N8. Fluorescence was quantified at 3, 24, 48 and 72 hours post-transfection by flow cytometry. The product of $GFP^+$ cells percentage and MFI (mean ± SD) was plotted in line graph (**A**). The fold change of AUC mean ± SD is shown in bar chart (**B**). **(C)** Secondary structures of selected N8 mutants with different identities predicted by RNAfold. **(D)** Secondary structures of full-length or truncated N8 were predicted by RNAfold. **(E-H)** Concatenated N8 and N9 did not show synergistic stabilizing activities. Secondary structures of concatenated N8 and N9 were predicted by RNAfold (**E**). HEK293T cells were transfected with d2EGFP mRNA carrying N8, N9 or their concatenated 3’UTRs. Fluorescence was quantified at 3, 24, 48 and 72 hours post-transfection by flow cytometry. The images of GFP positive cells were taken under microscopy at 48 hours (**F**). The product of $GFP^+$ cells percentage and MFI (mean ± SD) was plotted in line graph (**G**). The fold change of AUC mean ± SD is shown in bar chart (**H**).

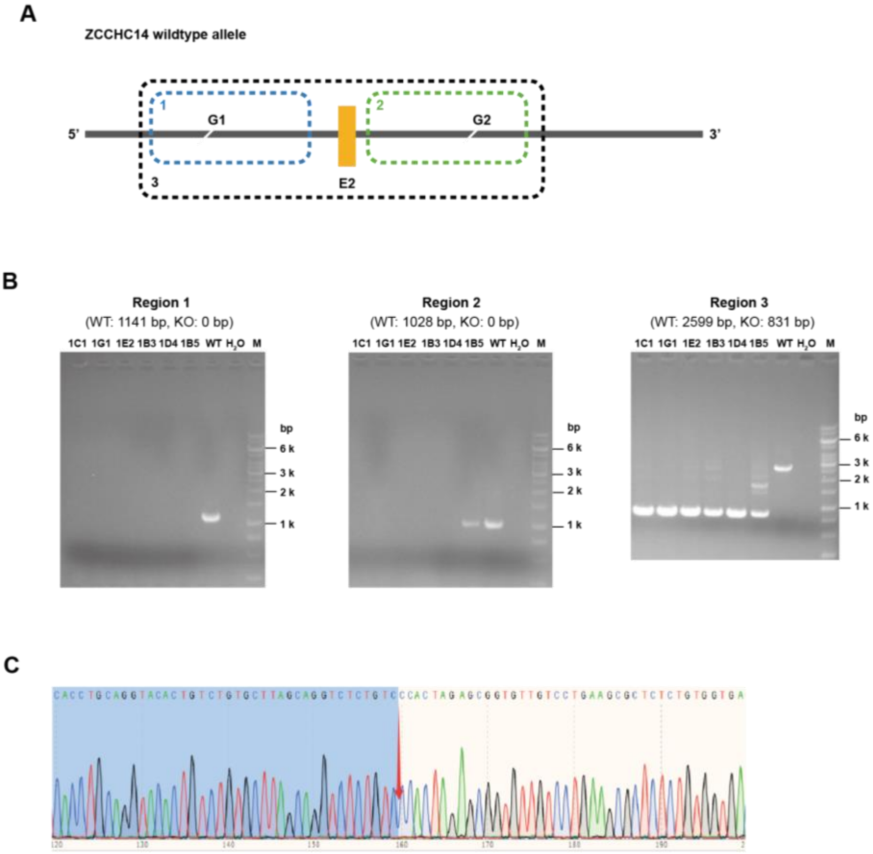



Figure S4. Generation of ZCCHC14 knockout cells. **(A)** Illustration of knockout design. The locations of guide RNAs (A1 and A2) are indicated. PCR regions are shown in dashed boxes. Exon 2 (E2) of ZCCHC14 is shown as a yellow box. **(B)** Identification of candidate clones by PCR. 1C1, 1G1, 1E2,1D4 are homozygotes. 1B5 is a heterozygote. **(C)** Genotype confirmation of 1G1 by Sange sequencing. 1769 bp of gene including exon 2 was deleted.
